# Inactivating fronto-parietal projections delays parietal action selection

**DOI:** 10.64898/2026.12.18.775220

**Authors:** Hao Guo, Michal G. Fortuna, Jannis Hainke, Alexander Gail

**Author notes:** **Corresponding author:** Alexander Gail.

## Abstract

Cognitive control enables the brain to produce responses that optimally serve behavioral goals, for example, guiding action according to currently valid task rules. Sensorimotor loops in the primate cerebral cortex are hypothesized to mediate cognitive control through frontal-to-parietal projections. The causal link underlying the interaction between frontal motor planning areas and parietal multisensory association areas for selecting actions according to a task rule has not yet been established. We tested the impact of frontal projections on parietal neural responses during a stimulus-response incompatibility (anti-reach) task with pathway-specific optogenetic inactivation. We virally transduced dorsal premotor cortex (PMd) and locally light-inactivated PMd axonal terminals in the parietal reach region (PRR). Disruption of PMd input affected local neural dynamics in PRR particularly during anti-reach trials by reducing the suppression of default motor-goal representation and delaying the remapping of the sensory input onto the associated motor output. Inactivation during instruction for movement initiation had no corresponding effects. Recurrent neural networks trained to solve an anti-reach task demonstrated susceptibility to perturbations that paralleled the physiological results only when assuming frontal-to-parietal rule integration. Our results provide evidence that rule-based motor-goal selection in parietal cortex partly depends on fronto-parietal input.

## Introduction

Actions beyond simple reflexes are rarely unconditional consequences of sensory input but subject to cognitive control. Fronto-parietal sensorimotor networks are well suited to integrate both aspects of goal-directed behavior and to decide among alternative actions in a context-sensitive way^1,2^. While the multisensory association cortex in the parietal lobe has access to sensory input from the different sensory modalities^3^, context-dependent valuation signals and rule-learning are prominent in frontal lobe association cortices^4–6^. The choice among alternative sensorimotor associations can be driven by sensory or value-based evidence in decision-making tasks^7–11^ or be disambiguated by explicit task rules^12–17^. Neural latencies suggest frontal-to-parietal information processing with frontal cortex signals leading over parietal signals^15,18–21^, but causal evidence is lacking. Using pathway-specific inactivation, we tested if rule-based sensory-to-motor mappings in parietal cortex depend on frontal-lobe input.

Examples of rule-based action selection are anti-reach or anti-saccade paradigms, where behavior requires a transformation (remapping) from the visually defined target location to an opposite-side motor goal^17,22–25^. This spatial remapping demands cognitive control to inhibit the prepotent default (“pro”) response and replace it according to the “anti” rule^4,22,26,27^. In the posterior parietal cortex (PPC), this remapping reflects a shift between competing candidate motor goals, i.e., from an initial pro- to a subsequent anti-goal representation, as the animal commits to the rule-based choice^23,28^. Neural selectivity for the task rule itself (pro or anti), instead, is almost absent in parietal cortex, in contrast to frontal cortex and frontal brain areas are considered the primary site of rule-related switching signals^6,29^. Consistent with this view, frontal areas have been shown to influence posterior parietal and even visual cortex^30^ for rule-based spatial remapping. Together, these findings suggest that frontal-to-parietal projections convey switching signals for context-sensitive sensory-to-motor remapping, particularly from dorsal premotor cortex (PMd) to the parietal reach region (PRR; specifically, the medial intraparietal area, MIP) in the context of reach goal selection.

The hypothesis is anatomically plausible because the ventral sector of area F2 (which we refer to as PMd here) projects to MIP through direct, monosynaptic connections^31,32^. PRR and neighboring regions, including area 5 and V6A in the PPC, encode spatial and other aspects of behavioral goals associated with bodily movement^3,33–35^, modulated by decision variables and task rules^17,23,25,28^. Likewise, PMd in the frontal lobe represents spatial motor goals together with decision variables and abstract task rules^13,15,28,36,37^.

In an anti-reach task (Fig. 1a), the frontal-to-parietal cognitive control hypothesis implies that PRR activity is initially driven by the location of the visual cue (the default response, or standard mapping). Only after a measurable latency, once the relevant rule has been established, does a switching signal from PMd transform cue-related PRR activity into a movement plan for the rule-appropriate, opposite-side goal (Fig. 1b). Our hypothesis predicts that the neural dynamics in PRR associated with spatial remapping depend on frontal input and should be perturbed when PMd input is lacking. Frontal input is expected to shape the direction of this transformation: it may (i) suppress persisting cue-related visual signals that would otherwise keep PRR activity locked to the cue and interfere with the correct anti-reach plan, and (ii) drive the system from cue-related to goal-related coding. An alternative hypothesis is that feedforward cue integration and local circuits in the PRR are sufficient for remapping (Fig. 1b).

**Fig. 1.**
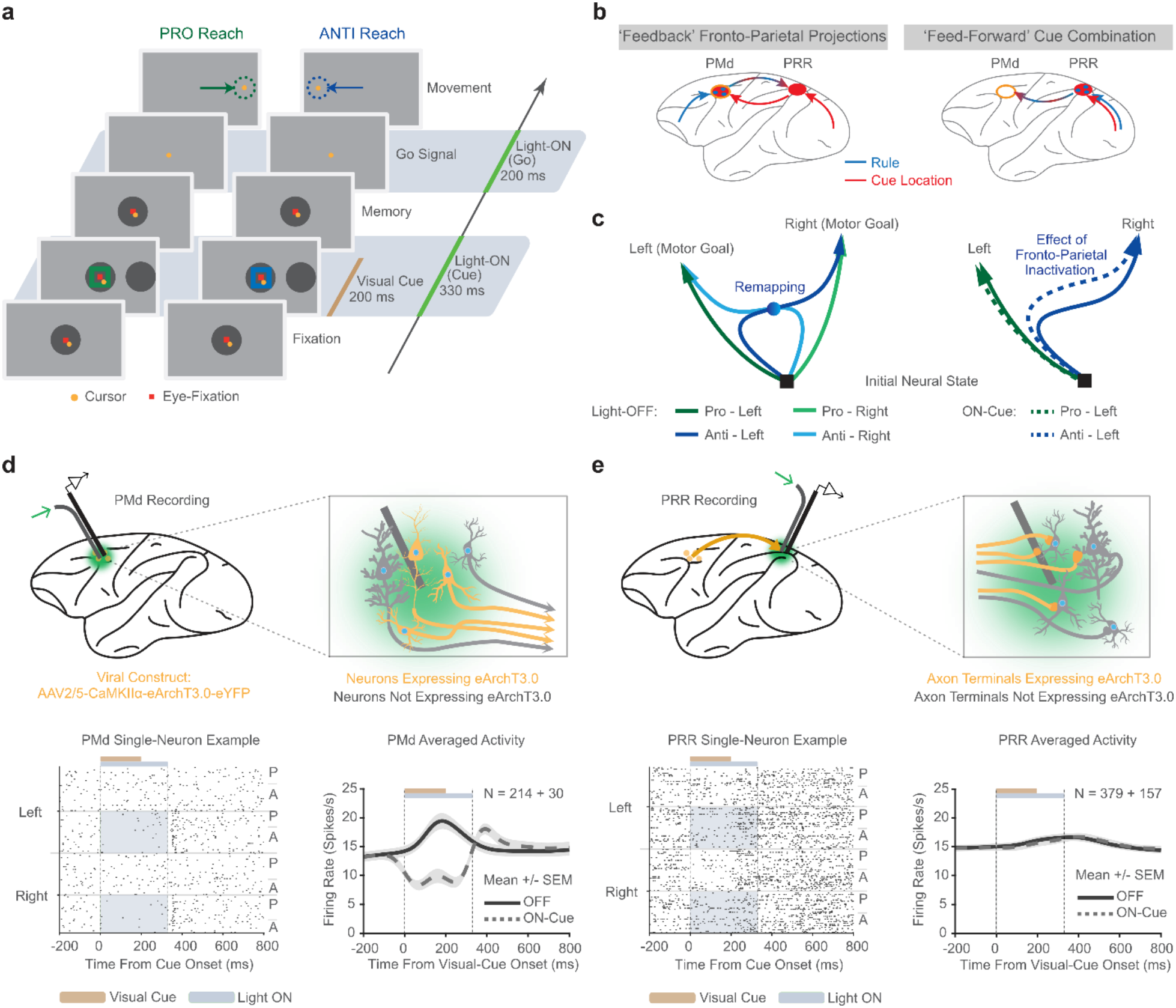
| Pathway-specific optogenetic inactivation during cognitive control a, Memory-guided anti-reach task. A visual cue (peripheral gray disc) was shown randomly at the 0, 90, 180, or 270 deg direction, while the rule cue (central colored frame) instructed pro or anti reaches to be conducted with a manipulandum (yellow cursor). Red dot: ocular fixation spot; central grey disc: hand-fixation area before reach. The arrow and dotted circle (not shown to the monkeys) illustrate the reach direction and target position which the monkey needed to acquire. Laser stimulation was applied during the presentation of the visual cue [Light-ON (Cue)] or during the go signal [Light-ON (Go)], randomly interleaved with no-stimulation trials (OFF), unnoticeable to the animal. **b,** Alternative hypotheses for the flow of rule and cue-location information between PMd and PRR: ‘feedback’ fronto-parietal projections (left) and ‘feed-forward’ cue combination (right). **c,** Hypothetical effects of PMd-to-RRR inactivation on neural dynamics in PRR. Neural trajectories show the rule-based mapping of a visual cue onto a reach goal at the position of the cue (“pro”, green) or opposite (“anti”, blue). The neural dynamics show the population activity evolve from an undecided initial state toward one of two choice-specific attractor states in response to task-dependent external input, e.g., reaching left or right depending the on the combination of spatial and rule cue, as observed previously17. The right schematic illustrates the hypothesized effect of fronto-parietal inactivation for the example of left-cue trajectories. **d,** Extracellular recordings and intracortical laser stimulation in PMd. Top: Electrodes immediately adjacent to an optical fiber (Extended Data Fig. 1b) allow to register light-induced inactivation of neurons expressing eArchT3.0 in the illuminated region (green). Bottom left: Spike raster of an example light-responsive PMd neuron sorted according to left and right cue locations and pro (P) vs anti (A) trials. Right: Peri-stimulus time histograms (PSTHs) of averaged neural activity of all recorded PMd neurons (N = 214 + 30) with and without laser stimulation. **e,** Same as in **d** for PRR (N = 379 + 157). Laser stimulation of axon terminals expressing eArchT3.0 locally inactivates the PMd-to-PRR direct projections, modulating individual neurons without changing average firing rate.

To test our fronto-parietal hypothesis, we used pathway-specific optogenetic inactivation^38^ to selectively inactivate the direct projection from PMd to PRR during an anti-reach task (Fig. 1c-d). This approach goes beyond functional connectivity measures by testing the causal contribution of a defined inter-areal pathway to rule-based sensory-to-motor remapping, a fundamental case of cognitive control. We show that when PMd inputs are locally disrupted, neural remapping dynamics in PRR are delayed particularly during anti-reach trials. The delay in remapping results from less efficient suppression of the default motor-goal representation, suggesting that frontal-to-parietal projections contribute to default-response inhibition.

## Results

### Optogenetic inactivation during cognitive control

Two rhesus macaques (Monkeys A and C) were trained to perform a memory-guided, center-out, anti-reach task requiring rule-based sensorimotor transformations (Fig. 1a). To select the correct movement goal, the animals had to integrate a visuo-spatial cue with a colored pro-anti rule cue presented simultaneously. The animals selected the correct target in 98% (monkey A) and 93% (monkey C) of otherwise correctly performed trials. Different to speeded reaction time tasks, reaction time differences between pro- and anti-reaches are not expected in a task with instructed delay^19^ and were not observed in our data.

To investigate the causal role of PMd-to-PRR projections during the rule-based reach goal selection, we implemented pathway-specific optogenetic inactivation. After larger-scale transduction of unilateral PMd (see Methods and Extended Data Fig. 1a), we applied light-induced inactivation during visual cue presentation [Light-ON (Cue) = ON-Cue] to manipulate neural activity at the time when the animals had to integrate spatial visual cue with the colored rule cue to determine the correct sensorimotor transformation. As a secondary stimulation condition, we applied light during the go-cue [Light-ON (Go) = ON-Go], when monkeys had to initiate their reaches based on the previously selected motor goal but did not have to integrate sensory with rule information any more (Fig. 1a). Simultaneously, we recorded neural activity from neurons near the light-source with a multichannel drive combining intracortical light application with extracellular recordings with four microelectrodes in the immediate surround (Fig. 1d, e and Extended Data Fig. 1b).

We validated successful neural transduction with light-induced inactivation in PMd. In many PMd neurons, spiking activity was completely silenced under light stimulation (Fig. 1d), in most others strongly reduced (Extended Data Fig. 2a, b). On average across neurons (N = 214 + 30), the spiking rate was reduced by 44.39% (Fig. 1d). We then applied light in PRR and recorded nearby neurons to assess the effects of pathway-specific inactivation of presynaptic PMd axon terminals. Light-application in PRR slightly modulated individual nearby neurons but had no effect on the average (N = 379 + 157) firing rates in PRR (Fig. 1e; Extended Data Fig. 2c, d). The absence of an average effect is expected, because PMd projections account for only a small fraction of the inputs to PRR neurons, compared with local connections and inputs from sensory and other parietal areas^32^. In the following, we analyze the more specific effects of PMd input inactivation on the PRR encoding of spatial reach goal information.

### Neural hypothesis and predictions

PRR population-level activity during anti-reaches is characterized by a transient spatial selectivity for the visual cue during the cue period, followed by sustained selectivity for the spatial movement goal during planning and reach^23,25^ (Fig. 2a). We tested our hypothesis that frontal input to PRR is involved in transforming the location of a visual cue into the correct movement goal in the anti-reach task. After demonstrating that local inactivation of PMd-to-PRR projections indeed affects the visuo-to-motor dynamics in PRR, we tested three more specific predictions. First, if frontal input is required to inhibit the visually driven default response, then its inactivation should not simply slow the transformation in PRR, like unspecific perturbations could also do, but should keep neural activity more aligned with the visual cue, so that early activity in anti-reach trials becomes more pro-like. Second, if frontal input plays a role in the remapping of the visual cue onto the reach motor goal, then the cue-to-goal transition should be hindered or slowed in the local population of PRR neurons deprived of PMd input. Third, if frontal input is specifically required to implement non-standard stimulus-response mappings, here the anti-rule, then changes in neural dynamics due to the presynaptic inactivation should be specific to anti- not pro-reaches.

**Fig. 2.**
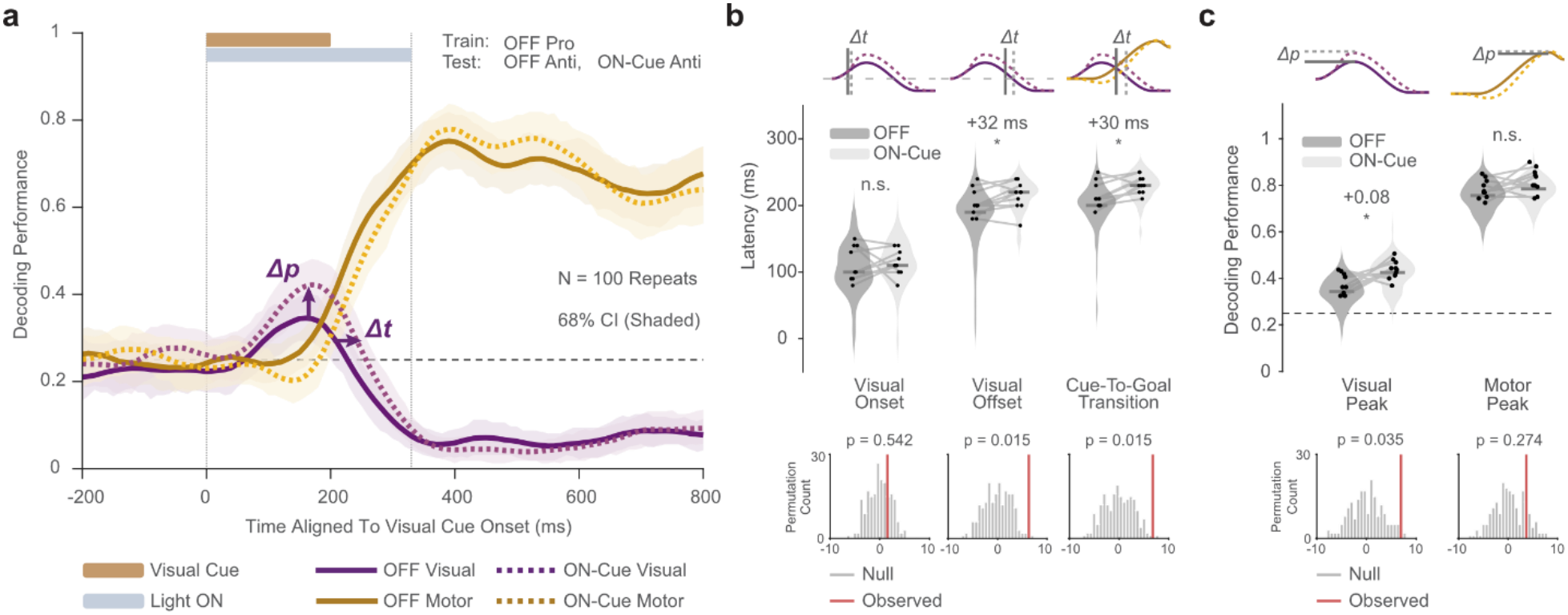
| Cross-decoding reveals prolonged visual coding and a delayed cue-to-goal transition. a, Cross-decoding performance: probability that the direction predicted in anti-trials (OFF a d ON-Cue) by a neural decoder trained on OFF pro trials matches the cue position (visual) or the opposite-side goal position (motor). Curves show means and 16th-84th percentiles (shaded) across 100 resamples of a pseudo-population of 379 units (chance level = 0.25). **b,** Changes in latency of visual onset, visual offset and cue-to-goal transition based on the distribution of decoding performances over all 100 paired resamples. Gray horizontal bars mark medians of the paired sets and black points connected by gray lines illustrate ten randomly sub-selected resample pairs (the same in every panel). Bottom: observed score (red line) compared to the null distributions (gray histograms) of the standardized paired signed-rank score across 200 OFF-ON label permutations for each endpoint (two-sided permutation test; *: *p* < 0.05). **c,** Changes in peak visual and motor decoding performance. Display conventions and statistical test as in **b**.

We will first quantify the effect of frontal-to-parietal inactivation on the visuomotor transformation as evident from cross-decoding analyses (Fig. 2), before testing all three specific predictions with neural state-space analyses (Figs. 3–5). Finally, we will demonstrate the plausibility of our interpretation with dual-module recurrent neural network (RNN) simulations (Fig. 6).

**Fig. 3.**
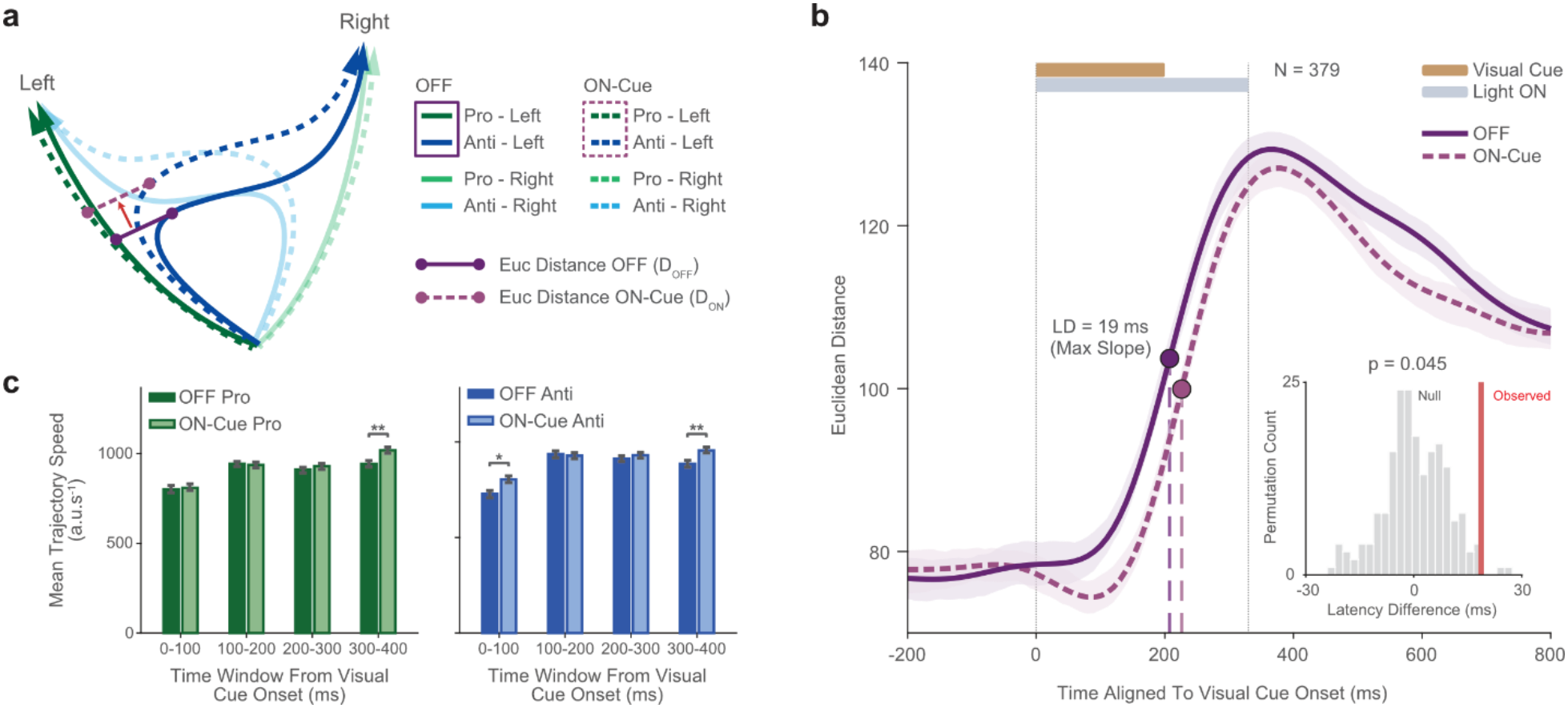
| Pronounced default response in neural state space. a, Hypothesized effects on neural trajectories if the default response (pro reach) attractor is strengthened. For each cue direction, the Euclidean distance between pro-and anti-reach trajectories sharing the same cue but leading to opposite motor goals was computed over time (for example, pro-left versus anti-left, where left denotes the cue position). A small distance indicates a co-evolution of pro- and anti-trajectories towards the neural state associated with a pro motor-goal (default response). The red arrow indicates the duration difference of this co-evolution for which we test in panel (**b**). **b,** Pro-anti distance for OFF and ON-Cue conditions. Traces show Euclidean distances in the full-dimensional space of all recorded units, averaged across the four cue directions; shading shows 16th-84th percentiles (trial-bootstrap, 100 resamples). The maximum slope latency (purple circles) was delayed by 19 ms in ON-Cue trials (two-sided permutation test, p = 0.045). Inset: Observed latency difference compared to null distribution of differences obtained by permuting OFF and ON-Cue trial labels (N = 200 permutations). **c,** Mean neural trajectory speed in four 100-ms windows for OFF and ON-Cue, separately for pro-and anti-reach trials. Error bars: 16th-84th percentiles (trial-bootstrap; 100 resamples); *: p<0.05; **: p<0.01 (two-sided permutation tests, N = 200 permutations).

**Fig. 4.**
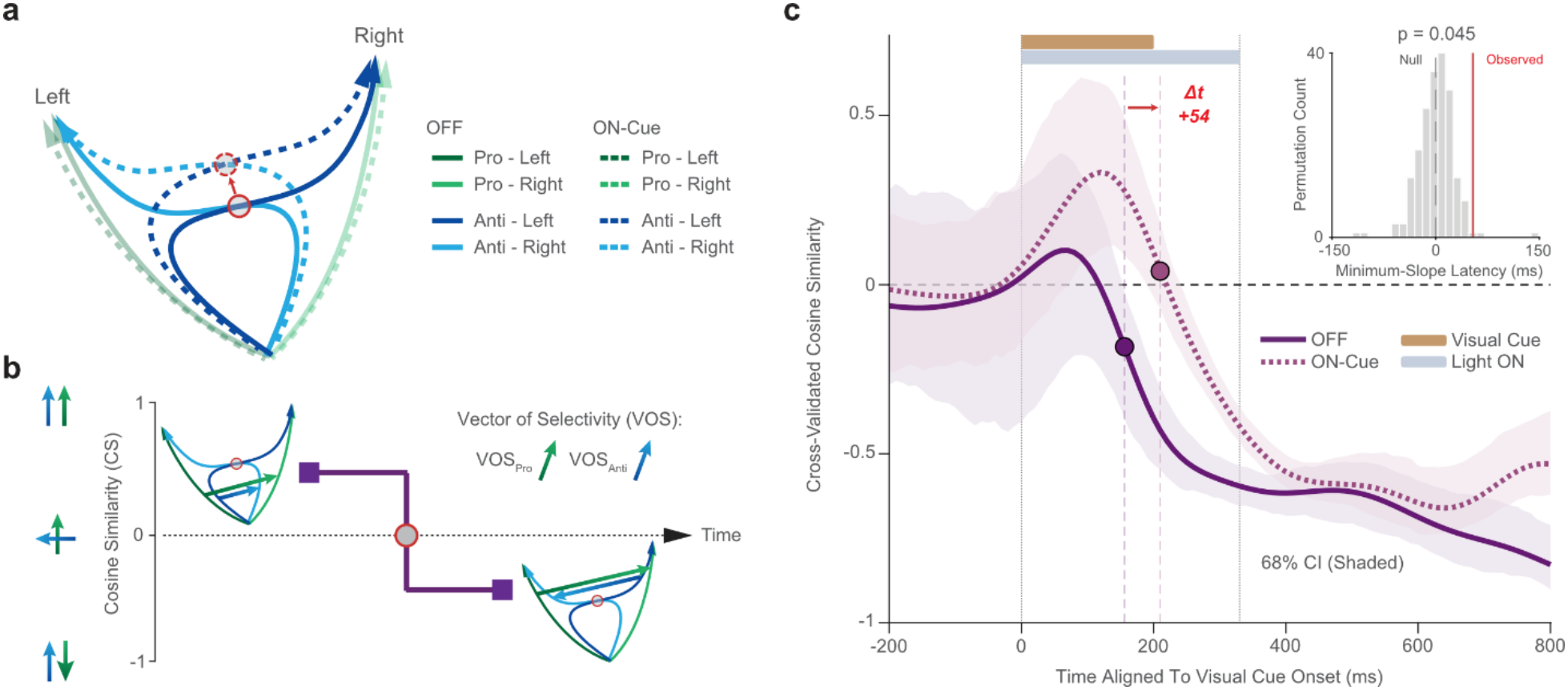
| Delayed remapping in neural state space. a, Hypothesized effects on neural trajectories regarding cue-to-goal remapping. **b,** The vector of selectivity (VOS; difference between left-and right-reach population states at matching time points within each task rule) in anti-reaches first matches the orientation of the pro-reach VOS and later inverts17, as indicated by a sign-inversion of their cosine similarity. **c,** Cosine similarity in OFF and ON-Cue trials; shading shows 16th-84th percentiles (trial-bootstrap, 100 resamples). The steepest decline (purple circles) was delayed by 54 ms in ON-Cue trials (two-sided permutation test, p = 0.045). Inset: Observed latency difference compared to null distribution of differences obtained by permuting OFF and ON-Cue trial labels (N = 200 permutations).

**Fig. 5.**
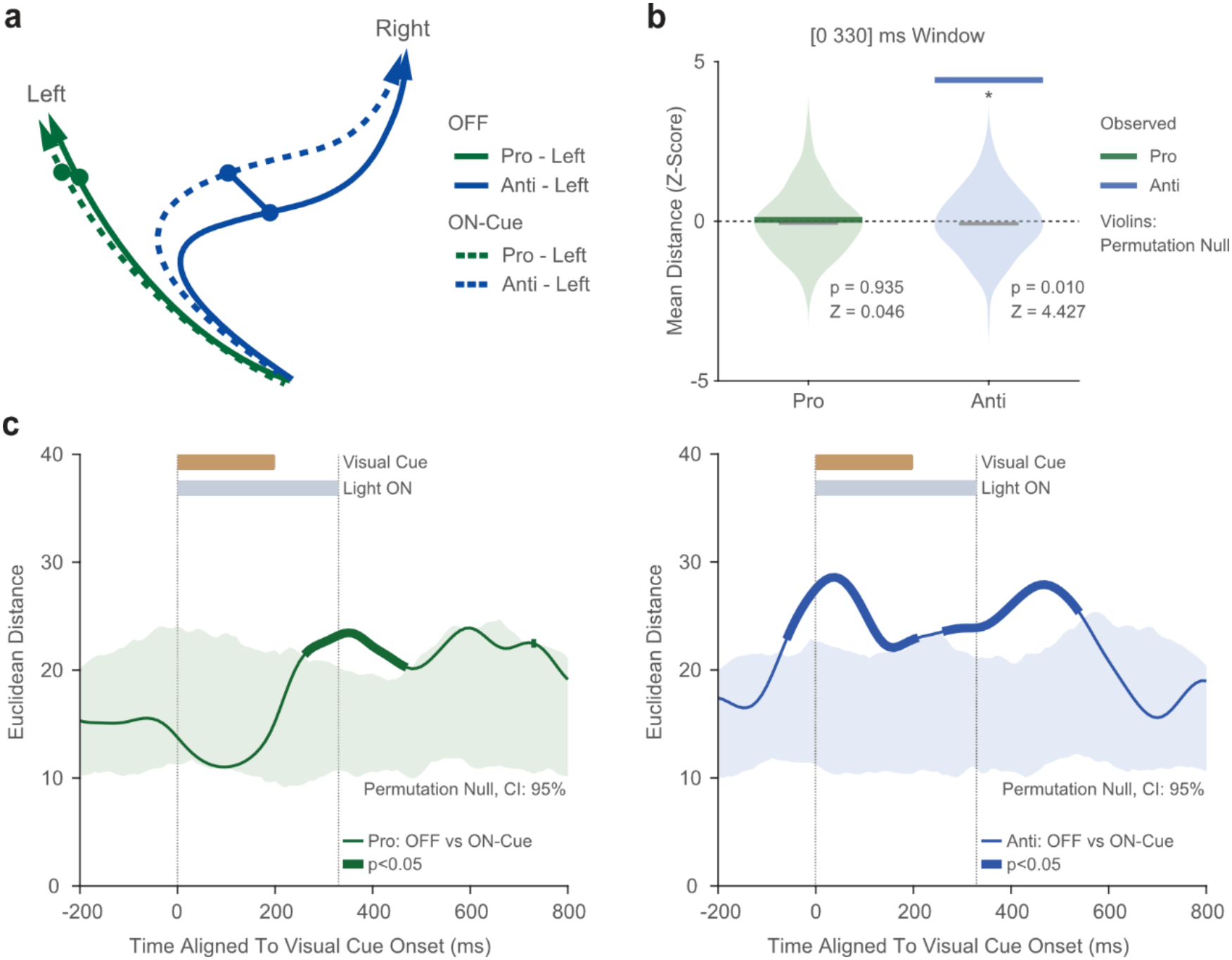
| PMd-to-PRR inactivation affects anti-reach dynamics. a, Hypothesized effects on neural trajectories within each task rule. For each task rule and cue direction, the Euclidean distance between OFF and ON-Cue trajectories was computed over time (for example, OFF anti-left versus ON-Cue anti-left, where left denotes the cue position). **b,** Average OFF-ON distance for pro-and anti-reach trials over the duration of the stimulation (0-330 ms). Observed distances compared to null distribution of distances obtained by permuting OFF and ON-Cue trial labels (N = 200 permutations). **c,** Instantaneous OFF-ON distance. Shading shows the 2.5th-97.5th percentiles of the null distribution of distances obtained by permuting OFF and ON-Cue trial labels (N = 200 permutations). Thick segments mark significant time bins (two-sided pointwise permutation test; p < 0.05).

**Fig. 6.**
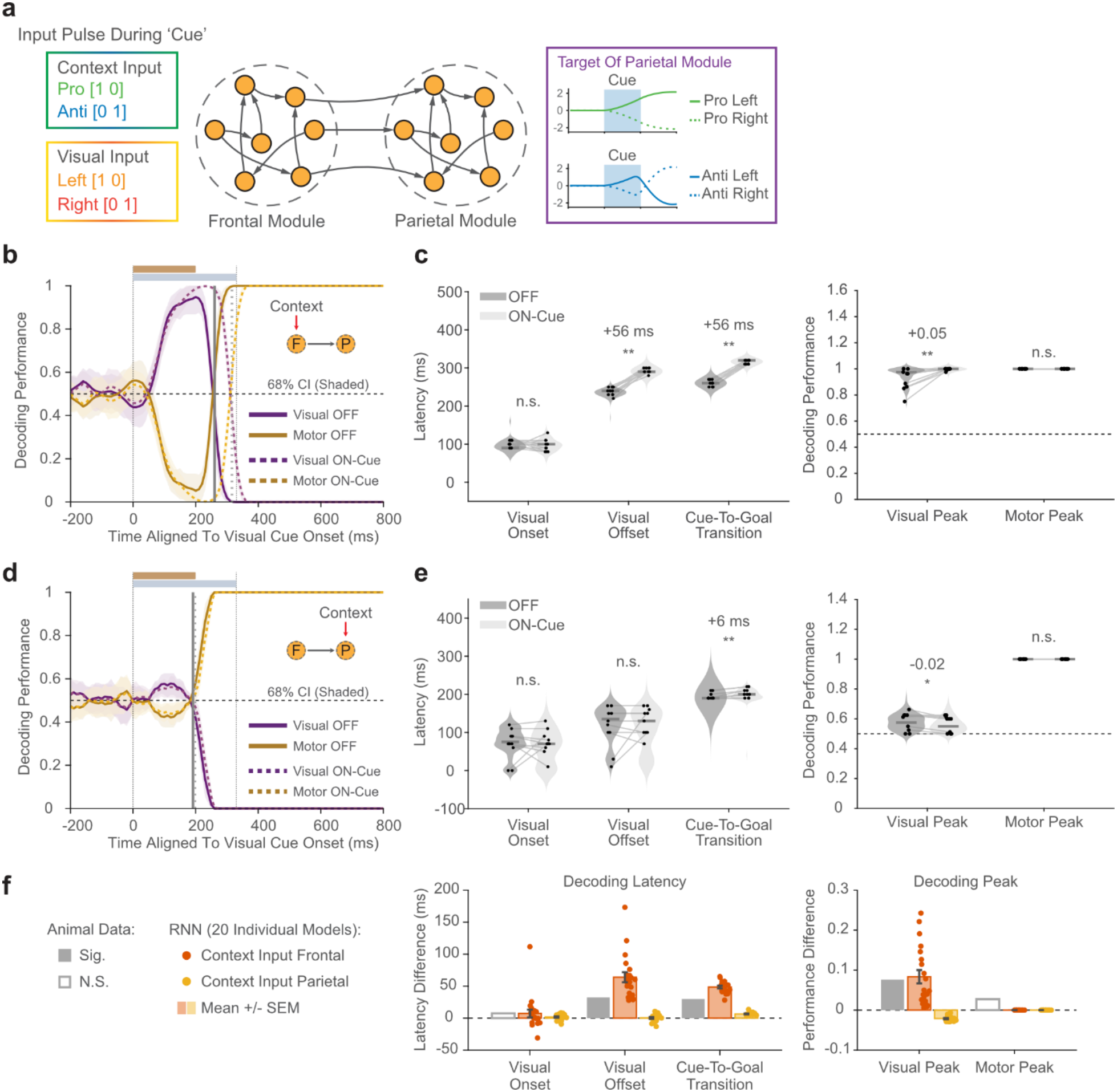
| Modular RNN model. **a**, Schematic of the RNN with a Parietal and Frontal module for testing the effects of fronto-parietal inactivation on different network architectures. The RNN receives simultaneous binary visual (left/right) and context (pro/anti) input during the cue period. The network was trained to generate output dynamics via a linear readout layer from Parietal units mimicking goal selection in a pro-and anti-reach task (see Methods). All networks (n = 20 per architecture) learned to generate the target outputs. **b**, Parietal-module activity of a representative network. Inset: Network architecture with context input to the Frontal module, corresponding to our neural hypothesis. 40% of frontal-to-parietal projections was inactivated in ON-Cue conditions. Cross-decoding performance (equivalent to main Fig. 2a) of 200 selected Parietal-module units (see Methods) of the representative network. Curves show means and 16th-84th percentiles (shaded) across 100 resamples (chance level = 0.5). **c**, Changes in latency and decoding performance of the representative network with the architecture in **b**. Left: Changes in latency of visual onset, visual offset and cue-to-goal transition. Right: Changes in peak visual and motor decoding performance. Values above the violins are the mean ON-minus-OFF differences. In these five measures, the Parietal-module population activity of the representative network recapitulates key features of empirical PRR population activity. **d**, Same as **b**, for a network architecture with the contextual input fed to the Parietal module instead of the Frontal module. **e**, Same as **c**, for a representative network with the architecture in **d**. **f**, Comparison of inactivation effects in both network architectures with monkey data. Parietal-module population activity of all 20 networks with context input to the Frontal module (orange; mean ± s.e.m. of n = 20 network initializations) qualitatively recapitulates cross-decoding results of PRR population activity (gray; filled: significant; open: not significantly different from zero in the corresponding PRR analysis (Fig. 2)). Chance decoding performance is 0.25 for PRR (four cue directions) and 0.5 for the networks (two cue directions), so the peak-performance panel compares changes in performance rather than absolute performance.

### Modified visuomotor transformation

A sensitive way of quantifying visuomotor transformations is time-resolved neural cross-decoding. We trained a k-nearest-neighbor classifier on the four directions in OFF (no light applied) pro-reach trials and then tested it on anti-reach trials in either the OFF or the ON-Cue condition. Visual and motor decoding accuracies were defined as the proportion of trials classified as the spatial cue or the opposite (motor-goal) direction, respectively. In OFF trials, time-resolved decoding initially reflected the spatial cue location and then inverted at 199 ± 14 ms (observed value ± bootstrap SD) after cue onset to then indicate the rule-compatible motor-goal position (Fig. 2a, solid curves). In detail, visual decoding emerged at 106 ± 15 ms (Fig. 2b) and peaked at 160 ms with a performance of 0.35 ± 0.04 (Fig. 2c), whereas motor-goal decoding peaked at 390 ms with a performance of 0.75 ± 0.03 (Fig. 2c). Such dynamic transition from visual- to motor-like decoding was repeatedly observed before in parietal and frontal sensorimotor areas^19,23^. Note that while we refer to the early spatial decoding as “visual” for convenience, we do not imply the underlying representation to be strictly sensory in nature; we rather interpret it as reflection of a default motor goal towards the location of the salient visuo-spatial cue.

This decoding pattern changed when we inactivated frontal projections. In ON-Cue trials, light application strengthened and prolonged the visual representation while delaying the emergence of the motor-goal representation (Fig. 2a, dotted curves). Visual decoding onset (113 ± 13 ms) did not significantly differ from the OFF trials (Fig. 2b; two-sided OFF-ON label-permutation test, *p* = 0.542). Peak visual decoding performance, instead, increased to 0.42 ± 0.03 (Fig. 2c; difference 0.08 ± 0.05; *p* = 0.035), and visual offset was delayed from 182 ± 17 ms in OFF trials to 214 ± 12 ms in ON-Cue trials (Fig. 2b; difference, 32 ± 21 ms; *p* = 0.015). In parallel, motor-goal decoding onset was delayed from 251 ± 20 ms to 283 ± 16 ms (difference, 33 ± 22 ms; *p* = 0.025), whereas peak motor-goal decoding performance (0.78 ± 0.03 at 390 ms) did not differ significantly from OFF (Fig. 2c; *p* = 0.274). As a consequence, the visuomotor transformation in the ON-Cue condition occurred at 229 ± 11 ms after cue onset, significantly later than in the OFF condition with 199 ± 14 ms (Fig. 2a, b; difference 30 ± 18 ms; *p* = 0.015).

Together, these findings suggest that PMd input facilitates the inhibition of the potent, cue-driven default motor plan, thereby permitting timely remapping during anti-reaches. When the PMd input is optogenetically inactivated, the default visuo-spatial representation gets disinhibited, which delays the transition to rule-appropriate motor-goal coding by 30 ms.

Cross-decoding reflects the combined information from pro and anti trials, since the decoder is trained on pro trials and applied to anti trials (see Methods). To learn more about the neural changes, including separate effects on pro and anti trials according to our third prediction, and to rule out potential confounds, we will use neural state-space analyses in the following.

### Pronounced default response

We used Euclidean distance of neural trajectories to directly test our prediction that the neural state in the ON-Cue condition evolves further towards the default response (the attractor associated with the pro-reach goal), as suggested by the strengthened decoding of the cue position shown in Fig. 2. For each cue direction, we computed the Euclidean distance between pro- and anti-reach trajectories that shared the same cue direction but required opposite motor goals (Fig. 3a). Distances were computed in the full-dimensional space of all units and averaged across the four cue directions. Small distances indicate that neural states evolve similarly in pro- and anti-reaches. The time of maximum slope (fastest increase) of the distance, i.e., turning away from the default response, was delayed by 19 ± 10 ms (226 ± 6 versus 208 ± 8 ms) in the ON-Cue compared to the OFF condition (Fig. 3b; two-sided OFF-ON label-permutation test, p = 0.045).

A delayed turn away from the default response would carry the neural state further away from the baseline state and towards the pro-target state in the ON-Cue than in the OFF condition, provided trajectories were not slower in the ON-Cue trials. There was no evidence of slower population dynamics under ON-Cue (Fig. 3c). Across all four cue directions, the mean trajectory speed was not significantly lower in ON-Cue in any 100-ms window from 0 to 400 ms after cue onset and was higher at 300-400 ms in both pro-reach and anti-reach trials [pro: (8.1 ± 2.4)%, p = 0.040; anti: (7.9 ± 2.2)%, p = 0.040; two-sided OFF-ON label-permutation test] and was also higher at 0-100 ms in anti-reach trials (10.3%; p = 0.025).

These results support our first prediction: when PMd input to PRR is inactivated, motor-goal coding emerges later because the cue-driven default response persists longer.

### Delayed spatial remapping

The dynamics of PRR population activity for reaches to different spatial goals in a 2-dimensional plane typically reflect in separate trajectories in a low-dimensional manifold of the neural state space. The dynamics in pro and in anti reaches thereby evolve largely within the same manifold and share overlapping (but opposite-side) endpoints^17^. This means, the neural trajectories in anti-reaches first align with the dynamics of pro-reaches that share the same visual cue (see previous paragraph) and later align with the trajectories of the opposite-side reach goal (Fig. 4a). The resulting crossing of these anti-reach trajectories for left and right trials marks the time point of remapping (Fig. 1c), which we expect to be delayed without frontal input (Fig. 4a).

In the neural state space, remapping means that the vector of selectivity (VOS) reverts its direction (Fig. 4b). We defined the VOS as the difference vector between population trajectories for left and right reaches in the space of the top six principal components. At each time t, we calculated the cross-validated cosine similarity between the VOS for pro-reaches and the VOS for anti-reaches at the same time. The VOS for anti-reaches is expected to first match the pro-reaches in orientation and later invert its orientation, leading to negative cosine-similarity^17^. In both, OFF and ON-Cue trials, cosine similarity declined after cue onset and became negative, consistent with remapping (Fig. 4c).

The time of steepest decline indicated that the latency of remapping is larger in ON-Cue compared to OFF trials. Cosine similarity reached its steepest decline 210 ± 19 ms after cue onset in ON-Cue and 156 ± 25 ms in OFF trials (difference, 54 ± 30 ms; two-sided OFF-ON label-permutation test, *p* = 0.045; Fig. 4b). These results show that the inversion of the VOS orientation between pro- and anti-reaches was delayed in ON-Cue trials.

The VOS results therefore support our prediction that pathway-specific optogenetic inactivation delays the visuomotor transformation in the local PRR population, namely the required spatial remapping from cue to motor goal.

### Inactivation affects anti-reaches

If inactivation of frontal inputs acts by enhancing the sensory-driven default response, as the stronger and prolonged decoding performance for the cue position (Fig. 2) and the further neural travel towards the pro-goal (Fig. 3) suggest, then its effect on motor-goal encoding should be context-dependent: Pro-reach trials, in which the visual cue and motor goal are spatially congruent, should be largely unaffected, whereas anti-reach trials, in which the visual representation must be inhibited and replaced by the opposite motor goal, should show a selective change. We tested this third prediction by comparing ON-Cue and OFF conditions separately in pro- and anti-trials (Fig. 5).

We computed the Euclidean distance between OFF and ON-Cue population trajectories separately for pro- and anti-reach trials, in a six-dimensional principal-component space determined in the OFF condition. Averaged over 0-330 ms after cue onset, the anti-reach OFF-ON distance was 4.43 null standard deviations above the mean of its permutation null (two-sided OFF-ON label-permutation test, p = 0.010), whereas the pro-reach distance did not differ from its null mean (p = 0.935; Fig. 5b). Thus, anti-reach activity significantly deviated between OFF and ON-Cue, whereas pro-reach trajectories on average over the stimulation period did not deviate from the OFF trajectories more than expected by chance.

Given the stronger and prolonged decoding performance for the cue position (Fig. 2), we asked if the anti-specific effect is uniformly distributed over the entire simulation period of 330 ms or rather linked to the local neural dynamics during visual cue processing. In anti-reach trials, the Euclidean distance between OFF and ON-Cue trajectories exceeded its permutation null almost throughout the entire stimulation period (two-sided pointwise OFF-ON label-permutation test, p < 0.05; Fig. 5c; negative latencies are a result of smoothing of the spiking rate data; see Methods). In pro-reach trials, instead, no significant separation was observed before 260 ms (Fig. 5c). This means, the enhanced decoding of the visual cue observed during the first 200-250 ms after cue onset (Fig. 2) is explained by an exclusively effect of inactivating frontal inputs during anti-trials.

Collectively, during the cue period, pathway-specific inactivation of PMd projections to PRR prolonged the default response, i.e., visually driven representations, and delayed the emergence of rule-based motor-goal coding. Effects of optogenetic inactivation were evident during anti-reach trials requiring cognitive override of the prepotent default response. The effects of cue-period stimulation are not observed during go-period stimulation (Extended Data Fig. 3a-d).

### RNN model supports fronto-parietal hypothesis

We built a dual-module RNN to simulate the effect of inactivating frontal-to-parietal projections on parietal population dynamics. We asked whether the OFF-ON differences in PRR population dynamics could be reproduced in the Parietal module of an RNN trained to perform a pro-/anti-reach task, when the frontal-to-parietal input was transiently reduced after training (see Methods).

The RNN consisted of a Parietal and a Frontal module. Both modules were structurally identical but differed in their input signals and an asymmetric connection between both modules. We fed the visual inputs (left/right visual cue as one-hot input; see Methods) to both modules and the contextual inputs (pro/anti) to the Frontal module (Fig. 6a, b). We first trained the model to perform the pro-/anti-reach task. For this, the Parietal module had to produce sustained left/right-side output when transiently cued with a left/right-side input. In pro trials, the target output had to match the cued side; in anti trials, it initially had to follow the cued side and then reverse to the opposite side (Fig. 6a). Consistent with previous modeling studies^17^, this configuration and training process succeeded in performing the pro-anti task. We then partially inactivated the frontal-to-parietal projections by scaling the input from the Frontal to the Parietal module to 60% of its trained strength in the period from 0 to 330 ms after cue onset (ON-Cue). The perturbation was not applied during training.

For each network initialization, we analyzed 200 Parietal-module units that were selected in OFF trials for strong late motor-goal selectivity relative to their early cue selectivity (see Methods). The resulting cross-decoding time courses in the Parietal module showed a characteristic visuo-to-motor transformation with a timeline very similar to the dynamics observed in our empirical data (Fig. 6b). Further, a simulated frontal-to-parietal inactivation prolonged visual decoding and delayed the cue-to-goal transition: visual offset shifted from 235 to 291 ms after cue onset (difference, +56 ms) and the cue-to-goal transition from 260 to 316 ms (+56 ms; two-sided ON-OFF label-permutation test, *p* = 0.005 for both), whereas visual onset did not differ significantly between conditions (95 versus 97 ms; *p* = 0.876). Peak visual decoding performance increased from 0.95 to 1.00 (*p* = 0.005). Peak motor-goal decoding performance was at ceiling (1.00) in both conditions.

As a control simulation, we also trained a second set of networks that differed only in that the contextual input was fed directly to the Parietal module instead of the Frontal module (Fig. 6d), so that the context information reached the Parietal module directly rather than through the frontal-to-parietal projection. In this case, inactivating frontal-to-parietal projections did neither change visual onset (74 versus 64 ms in OFF and ON-Cue, respectively; *p* = 0.522) nor visual offset (122 versus 109 ms; *p* = 0.448), and it only minimally delayed the cue-to-goal transition by 6 ms (192 versus 198 ms; *p* = 0.005; Fig. 6e). Peak visual decoding performance in this case slightly decreased from 0.58 to 0.56 (*p* = 0.015), and peak motor-goal decoding performance was again at ceiling in both conditions.

We quantified the inactivation-induced changes in the Parietal module for both network architectures and compared them with the pattern of results in the empirical data across the five measures reported in Fig. 2 (Fig. 6f). Across the 20 network initializations with contextual input to the Frontal module, the similarity of the measures with the empirical data demonstrates the ability of the RNN model not only to reproduce the task-adequate outputs, but also to capture the features of the observed optogenetic inactivation-related neural dynamics in monkey PRR. In the 20 networks with contextual input to the Parietal module, by contrast, several of the measures deviate clearly from the empirical data.

In conclusion, the simulations on an RNN trained without perturbation demonstrate that a transient reduction of frontal-to-parietal input leads to prolonged visual decoding and a delay of the cue-to-goal transition, explained by altered activity in anti-trials in the Parietal module, similar to what was observed in PRR under pathway-specific optogenetic inactivation of frontal-to-parietal projections.

## Discussion

Our study provides direct causal evidence that projections from primate frontal to parietal cortex carry rule-related cognitive control signals for selecting action. When we inactivated PMd input to PRR near the recorded neurons, local neural dynamics in PRR changed: First, the default response for pro reaches was enhanced, i.e., was suppressed less efficiently. Second, the reversal of the vector of selectivity from pro to anti was delayed. Third, the changes in the local neural dynamics selectively affected only anti-reaches. Our results show that PRR’s ability to generate spatial representations matching the rule-appropriate motor goal depends on input from PMd.

We further suggest that frontal-to-parietal projections do not merely impose global spatial biases on parietal processing but help implement task-specific rules of cognitive control. In the specific case of anti-reaches, they do so by supporting default response suppression.

We asked whether neural dynamics in parietal cortex during non-standard stimulus-response mapping, specifically spatial remapping according to abstract task rules^17^, depend on input from frontal cortex^39^ or whether they emerge locally within parietal circuits^40,41^. Previous support for the frontal-to-parietal hypothesis in spatial action selection has been indirect, lacking pathway-specific evidence. For example, latency analyses show that frontal activity can precede parietal activity during top-down executive processes^18,20,21^. For reaching, action-selection signals appear earlier in PMd than in PRR in spatial remapping tasks^15,19^. Functional connectivity analyses also suggest that frontal areas may play a driving role during action selection^1,42,43^. Yet, relative latency and functional connectivity do not prove that direct frontal-to-parietal projections causally support rule-based action selection. We provided such causal evidence by locally silencing the direct PMd-to-PRR projections at the time when visuo-spatial information is integrated with rule-related information, and we observed that rule-dependent motor goal encoding in PRR was substantially delayed in the local population of PRR neurons deprived of PMd input.

The effect of fronto-parietal inactivation is more specific than a spatial bias. Perturbation studies -including lesions, cortical cooling, microstimulation, and optogenetics -have been used before to study whether the frontal cortex is a causal source of top-down control^29,44–46^. Stimulating frontal oculomotor areas, for example, can bias visual representations^47^ and shape delay-period activity in posterior cortex^30^. Pathway-selective perturbations in spatial attention studies have shown that inactivating inter-areal connections weakens attentional modulation in visual cortex^48,49^. When we inactivated the direct PMd-to-PRR projections, the inhibition of the prepotent default response that is associated with the location of the transient salient spatial cue was impaired. This effect was specific to anti-reach trials, delaying the task-characteristic spatial remapping, but was not limited to subregions of the visual field. The pattern of results is consistent with frontal input affecting parietal processing to determine which spatial motor goal gains access to further computation. The specificity of the effect to anti trials and the fact that it applies to reach goals across the workspace indicates that frontal input in our case does more than just imposing a spatial bias signal and modulating response magnitude in earlier areas along the processing hierarchy^47–49^. Instead, it modulates the task-rule-specific time course of neural activity selectively in contexts that require enhanced cognitive control. Going beyond previous findings, our results therefore not only support the broader idea that frontal cortex exerts cognitive control over parietal cortex by providing a global spatial bias signal, but also show that frontal-to-parietal projections are involved in implementing a specific task rule.

Our results highlight the importance of frontal-to-parietal projections for task-specific cognitive control. They do not rule out the possibility that parietal cortex can also support action selection through its own circuitry. Several lines of evidence support a more distributed view^50^. First, parietal cortex can lead frontal cortex when the task depends more on sensory evaluation than on abstract rule implementation^40^ and the direction of inter-areal signaling between frontal and parietal cortex can reverse dynamically depending on perceptual certainty^18^. The anti-reach task in our study marks a hybrid case: the initially strongly sensory-driven responses to a highly salient cue dynamically transition to a cognitively controlled representation of the remapped motor goal. Our results show that already the suppression of the saliency-based bottom-up response and the following transition to the remapped goal are frontal-lobe dependent. Second, the degree to which parietal cortex depends on frontal input has been suggested to vary with the stage of learning^40^. Task-relevant representations in parietal cortex, for example, grow stronger for a well-learned categorization task^51^. Our animals were highly trained on the anti-reach task at the time of recording, showing that the observed frontal-to-parietal dependency persists beyond an initial learning period. Third, parietal cortex contains local circuit motifs that are capable of amplifying choice-selective signals and sustaining competition between alternative motor plans without ongoing frontal input^14,52–54^. This means that once a spatial signal appears in parietal cortex, whether from other sources or locally generated, the local circuits should be sufficient to convert it into a stable motor goal independent of external spatial input. A distributed, recurrent model of fronto-parietal control posits that the locus of leading activity shifts with task demands^39,55^. Within this framework, the key implication of our data is that frontal feedback plays an especially important role when the task requires actively overriding a sensory-driven default response.

By design, we purposefully perturbed only a small local fraction of the PMd-to-PRR projections transiently prior to an instructed delay period. With this manipulation we did not expect to induce behavioral changes. With this strategy, we were able to study the local changes in neural population dynamics in detail, avoiding potentially confounding effects of overt behavior changes or compensatory cognitive strategies as a result of repeated treatment and performance deficits.

Local changes in neural activity do not necessarily translate into measurable behavioral deficits^49,56–58^. This is particularly true in our case, where -different, for example, to visual cortices -there is no known spatial topography mapping the recording site to a position in the physical world. As a consequence, the behavioral testing is not restricted to a confined space that would correspond to the site of perturbation, making behavioral effects less likely. Furthermore, the PRR recording sites were deprived of PMd input only transiently in the critical phase when the animal integrates the visuo-spatial input with the currently valid task rule. Correspondingly, the local effects of perturbation were transient and the visuo-to-motor transformation still occurred at the same neural location after an additional delay. We attribute this delayed transformation at input-deprived sites to a “filling-in” from the surrounding unperturbed PRR activity via local horizontal connectivity. Attractor-like dynamics in PRR may progressively stabilize the evolving decision state and the neural dynamics may become increasingly resistant to disruption as the animal commits to a choice^57^. At the same time, partially redundant pathways via other areas might have provided sufficient information to compensate for the local loss of PMd-to-PRR information flow^56^. In either case, since the animals conducted an instructed delay task, the neural state at the time of movement initiation did no longer substantially differ between ON-Cue and OFF trials, explaining why no overt behavioral change should be expected.

Important questions remain open. First, while our results provide evidence for a frontal-lobe impact on parietal dynamics, it is unclear to which extend local processing in parietal cortex itself or mediated via other cortical or subcortical^59,60^ pathways also contribute to rule-based action selection. Second, it is not yet clear whether frontal cortex shapes parietal visuomotor dynamics mainly by suppressing the default response in a context-specific manner or if it is also needed to define the specific rule-appropriate alternative (‘anti’) reach goal. Testing for loss-of-function with a comprehensive large-scale inactivation of the cortico-cortical projections between PMd and PRR and comparing it to blockage of subcortical pathways will help answer these questions.

Our results go beyond the correlational evidence, namely latency differences and functional connectivity, that motivated the frontal-to-parietal hypothesis. By showing that inactivating direct PMd input disinhibits the default response in PRR and delays its replacement by the rule-appropriate goal, our findings provide causal evidence that direct frontal-to-parietal projections in rhesus monkeys contribute to parietal spatial remapping during rule-guided action selection.

## Methods

All experimental procedures have been approved by the responsible regional government office [Niedersächsisches Landesamt für Verbraucherschutz und Lebensmittelsicherheit (LAVES)] under permit numbers 3392-42502-04-13/1100 and 33.19-42502-04-18/2823, and comply with German Law and the European Directive 2010/63/EU regulating use of animals in research.

### Behavioral task

Two adult male rhesus monkeys (Monkeys A and C, both age 9) were trained to perform a memory-guided center-out anti-reach task. The monkey was required to guide a cursor on a computer screen in the frontoparallel plane via a haptic manipulandum (2 kHz sampling rate; Delta.3, Force Dimension, Nyon, Switzerland). The anti-reach task required the subjects to map a visual spatial cue onto one of two reach goals, either at the location of the cue (pro) or opposite to it (anti). The valid task rule (context) for each trial was instructed with a colored frame around the central eye fixation spot (Fig. 1a). Gaze was registered with an infrared camera (1 kHz sampling rate; EyeLink 1000 plus, SR Research, Ottawa, Canada). The color-neutral spatial cue was positioned at one of four peripheral positions (right, 0°; up, 90°; left, 180°; down, 270° direction), centered around the central fixation point at 8 cm eccentricity. The motor goal could only be defined uniquely by the combination of spatial and context cues. The eight reach conditions (two context conditions × four cue directions) were randomly interleaved such that they yielded approximately equal trial numbers across conditions within each recording session.

The timeline of the trials was as follows (Fig. 1a): The monkey initiated a trial by acquiring central eye fixation at a small red spot and moving the cursor within a hand fixation area which was defined by a grey disc surrounding the red eye fixation spot. A variable-length fixation period (800-1200 ms) was followed by a brief visual cue period (200 ms). The peripheral spatial cue and context cue were flashed simultaneously. For a variable duration after the cue period, the monkey had to keep both eye and hand fixation (memory period, 800-1200 ms). When the central hand fixation target turned off (go signal), the monkey had to reach toward the instructed invisible goal. The monkey received visual feedback about the correct movement goal (circular patch stimulus at the motor goal location) as soon as it acquired the correct position, or after the maximum movement period (600 ms) expired, in which case the trial was aborted. The monkey had to keep his hand at the reach goal location (feedback period, 200 ms) to successfully finish the trial and receive a liquid reward.

### Surgery and injection of viral vector

Two custom-fit recording chambers were implanted to the monkey’s skull above two 18-mm craniotomies contralateral to the handedness of the monkeys. The implantation of each chamber, one for PRR and the other for PMd, was guided by pre-surgical and confirmed by post-surgical structural MRI, aiming for locations halfway between pre-central dimple, arcuate spur and superior arcuate sulcus for PMd and the posterior-medial wall of the intraparietal sulcus for PRR (Extended Data Fig. 1c). Imaging was conducted under sedation, chamber implantation surgery and virus injection under general anesthesia.

We injected AAV2/5-CaMKIIα-eArchT3.0-eYFP into PMd according to a previously established injection protocol, for which histology suggested that it transduces a significant volume of PMd (about 18 mm^3^) from which monosynaptic projections terminate in PRR^31^. The here used construct is known to express along the axons^61,62^, which allowed us to inactivate axons of PMd neurons terminating in PRR by local application of light in PRR (see below).

The coordinates for virus injection were based on the MRI after the chamber implantation (Extended Data Fig. 1a). A small incision on dura was made for each injection site to facilitate the penetration. A microinjection Hamilton syringe (#701) loaded with 5 μl of virus (AAV2/5-CaMKIIα-eArchT3.0-eYFP; titer = 4 × 10^12^ genomes/ml; UNC Vector Core) was advanced into area PMd using an electric microdrive. We injected 1-1.5 μl at a rate of 250 nl/min at each depth. To examine viral vector-mediated opsin expression histologically, we injected two additional monkeys (Monkeys O and G) following an equivalent procedure. For a long-range axonal projection such as PMd to PRR, several weeks are necessary to obtain sufficient opsin expression in axonal terminals. We started electrophysiological recordings 8 weeks after injection.

Microelectrode recording sites were also guided by the MRI after chamber implantation and spanned the range of a few millimeters within each area (Extended Data Fig. 1b, c). The penetration sites for intracortical laser light application overlapped with the neural recording sites and were identified by neurophysiological single-unit recordings showing reach-goal selective planning activity at these and surrounding sites.

### Neural data acquisition

After the animals became proficient in the anti-reach task, neural activities of PRR and PMd were recorded with multiple electrodes in each area in each session. In PMd, the recording sites were within approximately the first 2 mm below cortical surface, in PRR at a nominal depth of approximately 3-7 mm.

We used a five-channel microdrive (Mini-Matrix; ThomasRECORDING, Giessen, Germany) for extracellular recordings in combination with intracortical laser stimulation (Extended Data Fig. 1b). The inter-tip linear distance between any of electrode and optical fiber was 350-1060 μm. The raw signals of the electrodes were preamplified (20×; ThomasRECORDING) and band-pass filtered into broadband data (154 Hz to 8.8 kHz). Spike times and spike waveforms were recorded after online spike sorting (SortClient; Plexon Inc., Dallas, USA) and later subjected to additional offline sorting (Offline Sorter; Plexon). All well-isolated task-responsive neurons were recorded, and no attempt was made to screen for neuronal tuning for reach direction or any other response property.

### Optogenetic inactivation protocol

Prior to each recording session, we used a handheld power meter (PM400; Thorlabs, Inc., Newton, USA) to calibrate the output power of a 532-nm green laser (LRS-0532; Laserglow Technologies, Toronto, Canada) as a function of analog input to the laser controller. The light power was kept between 12 and 16 mW at the tip of the optical fiber. After advancing the electrodes and optical fiber into area PMd and pausing 20-30 min to allow the tissue to stabilize, we isolated single-unit activity and recorded by randomly interleaving laser stimulation trials (ON-Cue) with no-laser trials (OFF). In ON-Cue trials a continuous 330-ms laser pulse was applied, starting simultaneously with the display of the spatial cue and context cue. The laser stimulation was not indicated to the animal.

### Neural data pre-processing

Single-trial firing rates were estimated by convolving discrete spike trains with a Gaussian kernel (σ = 50 ms) and the result resampled at 10 ms. All analyses used the interval from -200 to 800 ms relative to cue onset. Units were included when at least nine trials were available in every unit× direction× task-rule × stimulation condition. The combined dataset comprised 379 units in PRR from the two monkeys A and C (PRR A: 297; C: 82). A total of 214 PMd units were included under the same trial-count criterion as PRR units and pooled across the same two datasets (PMd A: 170; C: 44). This dataset with the 4-target task was used for all population-level analyses including decoding or neural state-space analyses (Figs. 2–6). When quantifying the efficacy of light stimulation based on single-neuron responses independent of target direction, we added a dataset from monkey C (PMd: 30 units; PRR: 157 units) recorded during a reaching task with only two cue positions (left and right) for completeness (Fig. 1d, e; Extended Data Fig. 2b, d). Peri-stimulus time histograms (PSTHs) aligned to visual-cue onset were computed and averaged across all these PMd and PRR units separately to test for grand-average effects of stimulation (Fig. 1d, e).

To characterize population-level neural dynamics, we defined a high-dimensional neural state space in which each orthogonal dimension corresponds to the trial-averaged response of one neuron, where most neurons were not recorded simultaneously (pseudo-population).

### Neural cross-decoding

At each 10-ms time bin, we constructed population response vectors from all included neurons and trained a 4-way classifier for reach direction on pro-reach trials from the OFF condition. The classifier was then tested on anti-reach trials from the OFF and the ON-Cue condition, respectively (cross-decoding). Because, in pro trials, cue location and movement goal are aligned, classifier output could be evaluated on anti trials relative to either the visual cue direction or to the opposite-side motor goal from the same decoding model (Fig. 2a). Since pro and anti goal define two out of four mutually exclusive directions, these two decoder accuracies are statistically partially dependent, but not completely, and we computed both.

Eight trials were randomly selected without replacement for each recorded unit and cue direction in each of 100 resamples, separately for OFF pro-reach, OFF anti-reach and ON-Cue anti-reach trials. Drawing eight of at least nine available trials allowed the sampled subset to vary across resamples for every recorded unit, cue direction and trial type. Single-trial responses across units were assembled into eight pseudo-population samples per cue direction and trial type for decoding. The same OFF pro-reach training samples were used to decode both the OFF and the ON-Cue anti-reach samples of a resample, so that OFF and ON-Cue decoding performance were paired by resample. Within each resample, we used leave-one-trial-out cross-validation across the 8 sampled trials. In each fold, one trial per direction was held out for testing and the remaining trials (seven per direction) were used for training. Classification was performed with a k-nearest-neighbor classifier (k = 5, Euclidean distance, standardized features). Visual decoding performance was defined as the proportion of anti-reach trials for which the cue direction was correctly classified, motor-goal decoding performance as the proportion for which the direction opposite the cue was correctly classified.

Decoding performance as function of time was further characterized and compared between OFF and ON-Cue conditions. Visual onset and offset were defined separately for each condition and resample from the chance-referenced full duration at half maximum (half of the above-chance signal): With P the first maximum of the visual decoding performance and c = 0.25 the chance level, the threshold was c + 0.5(P -c); visual onset and offset were the first and last sampled bins at or above threshold that contained this maximum. Motor-goal onset was obtained by applying the same rational to the motor-goal decoding performance. The time of the cue-to-goal transition was defined as the first bin of the first five consecutive 10-ms bins in which the motor-goal performance exceeded visual performance (= intersection of visual and motor decoding performance).

For decoding-based descriptive statistics, the paired set comprised 100 resamples. Condition differences were assessed with a two-sided paired OFF-ON label-permutation test. For each recorded unit and cue direction, OFF and ON-Cue anti-reach trials were pooled and their condition labels reassigned without replacement, preserving the original numbers of OFF and ON-Cue trials. The same trained classifiers were applied to the observed and permuted anti-reach trials. For the observed value and each of the permutations (*N_perm_* = 200), 100 paired inner resamples were generated and the same latency- and peak- statistics were calculated. The test statistic was a standardized paired signed-rank score,

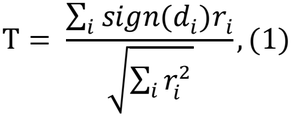

where *d_i_* are the paired ON-Cue minus OFF differences remaining after removal of zeros and *r_i_* are the ranks of |*d_i_*|. The two-sided p value was

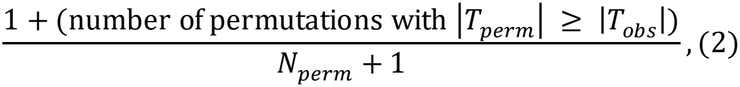

### Euclidean distance between neural trajectories

Trial-averaged trajectories were obtained for each cue direction, separately for the OFF Pro, OFF Anti, ON-Cue Pro and ON-Cue Anti conditions, for example, *X_OFF_*_,*Pro*,*Left*_ (*t*) ∈ ℝ*^N^*, where N is the number of recorded neurons and *OFF*, *Pro*, *Left* indexes task condition. For task conditions a and b, time t, the Euclidean distance is

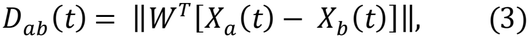

where *W* maps the difference vector onto the analysis space: W is the identity matrix in the full-dimensional space, in which each recorded unit contributes one dimension; W is a N × 6 matrix of principal-component loadings in a six-dimensional space.

Pro-Anti Euclidean distances were computed between conditions sharing the same visual cue but leading to opposite motor goals (for example, Pro-Left versus Anti-Left, where left denotes the cue direction). All distances were computed separately for each cue direction and then averaged across directions. This produced one Pro-Anti distance time course, separately for OFF and ON-Cue, *D̅_OFF_* and *D̅_ON_*. Pro-Anti distances (Fig. 3b) were computed in the full-dimensional space, and OFF-ON distances (Fig. 5b) in a six-dimensional principal-component space.

We used a bootstrap approach to quantify spread of trajectory-based measures like Euclidean distance: within each unit, trials were resampled 100 times with replacement separately for each combination of cue direction, rule and stimulation condition, retaining the original trial count for that condition. For each bootstrap resample, distances were averaged across cue directions as for the observed data.

For permutation tests, the randomly interleaved OFF and ON-Cue trials were pooled within each unit, cue direction and task rule and reassigned without replacement 200 times, preserving the original trial counts. In each permutation, condition means and distances were recomputed in the same way as for the observed data.

### Latency of trajectory separations

Pro-Anti separation latency (Fig. 3) was defined as the time of the maximum positive slope of *D̅_OFF_* or *D̅_ON_*. The latency differences between conditions were defined as ON-minus-OFF, so that a positive value indicates later Pro-Anti separation under ON-Cue. The same definitions were applied to every permutation, and the two-sided p value was the proportion of permutations, in which the absolute latency difference was at least as large as the observed absolute difference.

ON-OFF distances (Fig. 5) were compared between conditions on average over the time window from 0 to 330 ms after cue onset and in a time-resolved manner. Both analyses were conducted separately for pro- and anti-reach trials. For the average effect across time, observed window means were compared with the window means of the same 200 permutation curves, using a two-sided p value. The deviation of the observed mean from the null mean was expressed in units of the null standard deviation, as a descriptive standardization. Time-resolved ON-OFF distances were tested against their own permutation null at each time point.

Because Euclidean distances are non-negative and remain positive under the null owing to trial variability, observed distances were evaluated against the label-permutation distribution rather than against zero. At each time point, the two-sided p value was calculated.

### Neural trajectory speed

Neural speed was defined as the Euclidean norm of the velocity, calculated based on trial-averaged population activity for each cue direction and then averaged across directions. The mean speed was calculated in four 100-ms windows from 0 to 400 ms after cue onset and compared between ON-Cue and OFF separately for pro- and anti-reach trials. Variability was quantified with a trial bootstrap (100 resamples), as median-centered 16th-84th percentile spread, and each comparison used the same OFF-ON label-permutation test (200 permutations), with the absolute OFF-ON difference in window-mean speed as the statistic.

### Cosine similarity based on the vector of selectivity (VOSs)

For each stimulation condition (OFF and ON-Cue), PCA was fitted to the all-trial mean firing rates for both task rules and both directions; the first six principal components (PCs) defined the population state space. At each time point and for each rule (pro and anti), the vector of selectivity (VOS) was the difference between the left and right (180° minus 0°) population activity vectors, projected into the six-dimensional PC space of the corresponding stimulation condition.

Cosine similarity was computed separately for OFF and ON-Cue trials with split-half cross-validatione. For each neuron and each combination of cue direction, task rule and stimulation condition, trials were randomly divided without replacement into two complementary halves, and VOSs were computed from the mean firing rates of each half. Pro-Anti cosine similarity between matching time points was calculated between the VOS in pro trials from one half and the VOS in anti trials from the other half, for both assignments of the halves, and the two values were averaged; values of +1 and −1 indicate aligned and anti-aligned selectivity, respectively. This procedure was repeated for 100 random divisions, and the cosine similarities were averaged across divisions. Because PCA was fitted once to the all-trial means of each stimulation condition before the divisions, both halves were projected onto the same loading vectors.

### Latency of the Pro-Anti cosine-similarity decline

For every cosine-similarity curve, the latency of the fastest decline was defined as the time of the most negative slope of the curve. ON-Cue and OFF latencies were compared with a two-sided OFF-ON label-permutation test. OFF and ON-Cue trial labels were reassigned 200 times within each neuron, cue direction and task rule, preserving the original numbers of OFF and ON-Cue trials. For each reassignment the split-half cosine similarities and latencies were recomputed. The p value was the proportion of permutations whose absolute ON-OFF latency difference was at least as large as the observed absolute difference.

Trial-sampling variability was estimated with 100 bootstraps. Within each neuron, trials were resampled with replacement separately for each combination of cue direction, rule and stimulation condition, retaining the original trial count for that combination. Displayed bands are median-centered 16th-84th percentiles of the bootstrap curves; they describe trial-sampling variability and were not used for hypothesis tests.

### Recurrent neural network model

The neural network contained two recurrent modules, each consisting of 400 units, which we refer to as the Frontal module and the Parietal module. To mimic the hierarchical architecture and function of the cortical pathways^63^, including the known initial visuo-spatial representation of the spatial cue during anti-reaches in PMd and PRR^19^, both modules received the same spatial input. For simplicity, the model task had two possible cue directions only, so that we could model the spatial input as a two-element, one-hot signal vector ([1 0] for left, [0 1] for right). An additional context signal was fed into the Frontal module (test model) or into the Parietal module (control model). The context cue of the pro-/anti-reach task was simulated by a two-element, one-hot signal for the pro cue ([2 0]) and the anti cue ([0 2]), respectively. Within the 200-ms cue period, both the spatial and context signals increased linearly from zero to full amplitude.

We read out the Parietal module via an output layer to decode the Parietal-module activity with respect to left/right reach goal information. The output layer had one output unit: a scalar signal that is positive for a left and negative for a right reach goal. The mean target trajectory was held constant at its value at 400 ms until 800 ms after visual cue onset (Fig. 6a, shown until 400 ms for better visibility), with same Gaussian noise added at each time point. The networks were trained to maintain the target output through their recurrent dynamics, without explicitly clamping the network output.

Normally distributed noise (standard deviation = 10% of the maximum absolute amplitude of the trial-averaged target trajectories) was added to the target output signals to improve the robustness of the optimization. Independent Gaussian noise (10%) was also added to every input channel. Target and input noise were generated once for each trial, and all networks were trained and tested on the same trials.

Recurrent connections within each module and the connections from the Frontal to the Parietal module, and from the Parietal module to the output layer were connected all-to-all. The model dynamics are given by^17^:

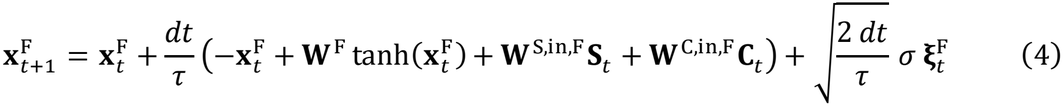

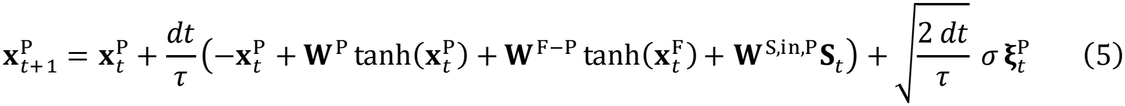

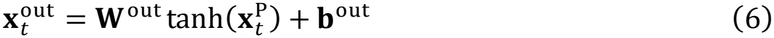

where **x**^F^ and **x**^P^ describe the network activity in the Frontal module and the Parietal module, respectively. **W**^F^ (**W**^P^) defines the recurrent connectivity matrix within the Frontal (Parietal) module. The connectivity matrix from the Frontal module to the Parietal module is given by **W**^F−P^.

In the test model (Fig. 6b-c), the spatial (contextual) input connectivity matrix for the Frontal module is given by **W**^S,in,F^ (**W**^C,in,F^), for the Parietal module by **W**^S,in,P^. **S**_*t*_ (**C**_*t*_) represents the two-element spatial (contextual) cue described above. The output **x**^out^ is decoded from the Parietal-module activity via the output connectivity matrix **W**^out^ and the bias term **b**^out^. The time constant was *τ* = 50 ms and the integration time step was *dt* = 10 ms. Process noise is defined by 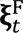 and 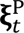, vectors of random numbers, drawn independently for every unit, time step and trial from a normal distribution with *σ* = 0.02. Process noise was present during both training and testing. In the control model (Fig. 6d, e), the context term **W**^C,in,P^**C**_*t*_ entered equation (4) instead of the term **W**^C,in,F^**C**_*t*_. The states of both modules were set to zero at the start of each trial. Weights were randomly initialized with the default uniform initializers of PyTorch64; no sign constraints were imposed on the weights, and only the output layer had a bias.

We trained each of the two models on all four combinations of cue side and task rule in a single training stage. The frontal-to-parietal connections were not perturbed during training. Each model had to produce sustained left/right-side output when transiently cued with a left/right-side input. We trained both architectures for 400 update steps to ensure that the training mean squared error (MSE) fell below 0.1. Each update used a batch of 40 trials drawn without replacement from the 720 training trials (180 per combination of cue position and task rule). The loss function is defined as

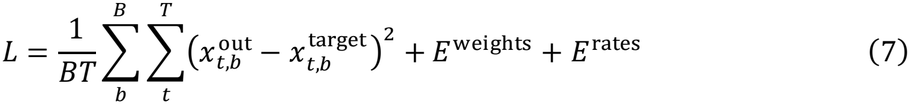

where the training batch size *B* was 40, and the number of time steps *T* was 101 bins (−200 to 800 ms relative to cue onset in 10-ms steps). The regularization terms on the weights and the rates are given by

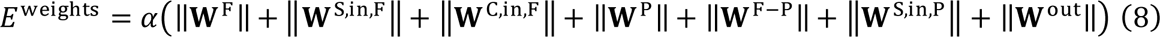

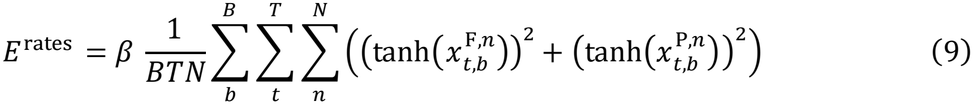

Here, ‖⋅‖ denotes the Frobenius norm (not squared), *α* = 10^−3^ and *β* = 0.8. *N* = 400 is the number of units per module. In the second architecture, **W**^C,in,P^ replaced **W**^C,in,F^ in equation (8).

The RNN were trained using the Adam optimizer (learning rate = 0.0001) implemented in PyTorch. Gradients were computed by backpropagation through the full trial, and their global norm was clipped at 0.2 before each update. We trained 20 different networks for each of the two architectures by generating new sets of batches and randomly initializing the network weights. Networks of the two architectures that shared a random seed had identical initial weights and training batches.

After training was accomplished, we froze the weights and simulated the optogenetic perturbation by partially inactivating the frontal-to-parietal projections only. For this, we multiplied the inter-module input **W**^F−P^ tanh(**x**_*t*_^F^) by 0.6, a reduction of 40%, from 0 to 330 ms after cue onset (ON-Cue). OFF simulations were run without the perturbation. OFF and ON-Cue simulations of a network used the same data trials and the same realizations of input and process noise.

### Analysis of RNN activity

We decoded the activity of the Parietal module using 80 trials (20 per combination of cue position and task rule). All analyses used the activity tanh(**x**^P^) of the Parietal module in the 20 trials for each combination of cue side, task rule and stimulation condition (OFF or ON-Cue). In each network, the analyses were restricted to the 200 most strongly motor-related neurons of the 400 Parietal-module units, selected from OFF trials. This was done because we were interested in the effects of perturbation on the cue-to-goal transition. The 200 units were identified by computing the left-right discriminability *d*′ separately for pro and anti trials for every unit. Since the model task consisted only of two possible directions, the sum of the two discriminability values indexed visual selectivity, and their difference indexed motor selectivity. Units were ranked by the ratio of their mean squared motor selectivity to their mean squared visual selectivity, and the 200 highest-ranked units were retained in all analyses, resamples and permutations.

The selected Parietal-module activity was analyzed with the same procedures, endpoint definitions and numbers of resamples, bootstraps and permutations as the PRR data: cross-decoding from OFF pro trials to OFF and ON-Cue anti trials (Fig. 6b, d). Note that because all units of a network are simulated in the same trials, every population sample comprised the activity of all selected units in one simulated trial, rather than responses combined across separately sampled trials of sequentially recorded units. For an illustrative comparison with PRR decoding (Fig. 2), we performed comparable statistical tests on one representative example network of each architecture (network 1; Fig. 6c, e). For these two networks, OFF and ON-Cue were compared with the same two-sided OFF-ON label-permutation tests as for the PRR data (200 permutations)..

Across networks of the same architecture, each analysis measure was summarized as the mean ± s.e.m. of the 20 network values (n = 20 trained networks; Fig. 6f). For the decoding endpoints, this value was the mean paired ON-minus-OFF difference across the resamples in which the endpoint was defined in both conditions. The PRR values (Fig. 6f, Animal Data) shown for comparison are the estimates from the empirical dataset and have no across-network error.

## Extended Data Figures

**Extended Data Fig. 1.**
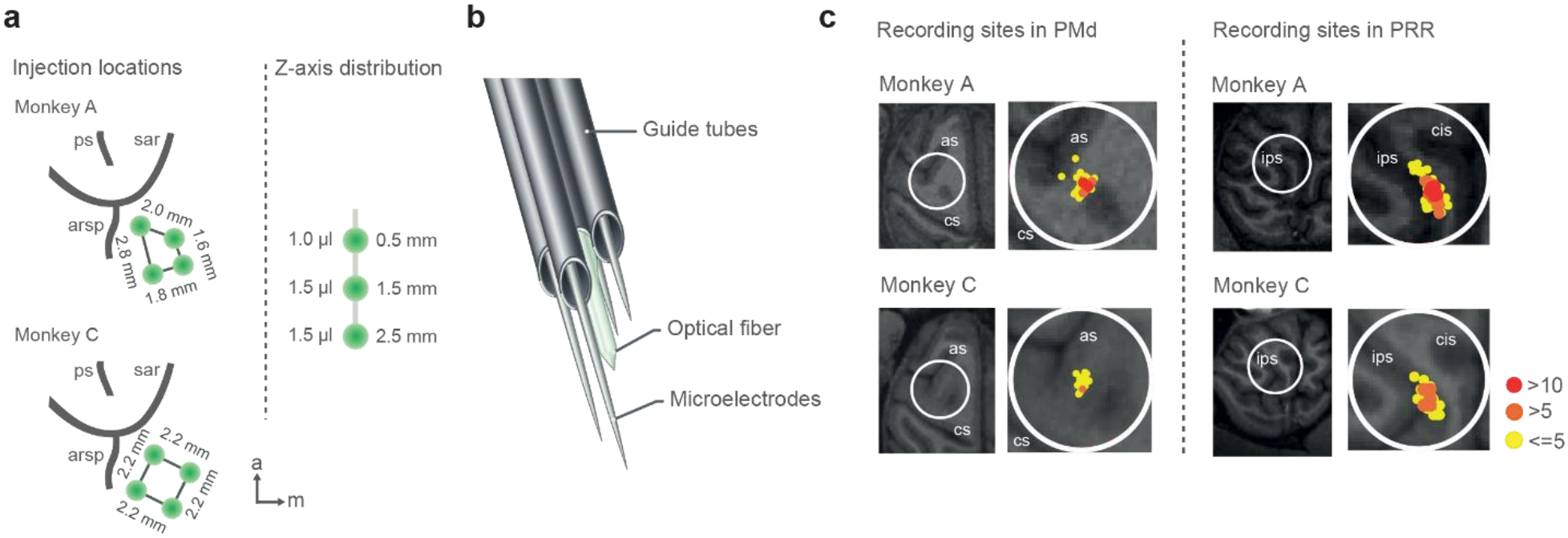
| Recording arrangement, viral injection sites and neural recording sites. **a,** Locations and depths of viral injections according to an injection protocol known to result in a continuous volume of transduced cells spanning several millimeters in each direction31. We located four injection sites, with adjacent sites horizontally spaced 1.6-2.8 mm apart. At each site, three depths spaced 1.0 mm apart were used for small bolus injections along a track perpendicular to the brain surface. We first advanced the tip of the needle to the deepest point of each injection site and began the first of a series of injections. Each injection was then followed by a 5 min wait period before slowly retracting the needle to the next depth. This process continued until reaching the shallowest point of each injection site, resulting in 12 injections and a total of 16 μl injected into PMd. **b**, Schematic of the fiber and electrodes arrangement in a 5-channel Mini-Matrix (ThomasRECORDING, Giessen, Germany). The central guide tube houses an optical fiber with a pyramidal tip, and each of the four surrounding guide tubes houses one metal microelectrode. Fiber and each electrode are individually adjustable in depth. For recording in the illuminated volume, the microelectrodes were typically lowered slightly deeper (0-1000 µm) into the tissue than the optical fiber and optimized in position for single unit isolation. **c**, Recording sites in the dorsal premotor cortex (PMd; overlapping with virally transduced volume) and parietal reach region (PRR) of each of the two monkeys.

**Extended Data Fig. 2.**
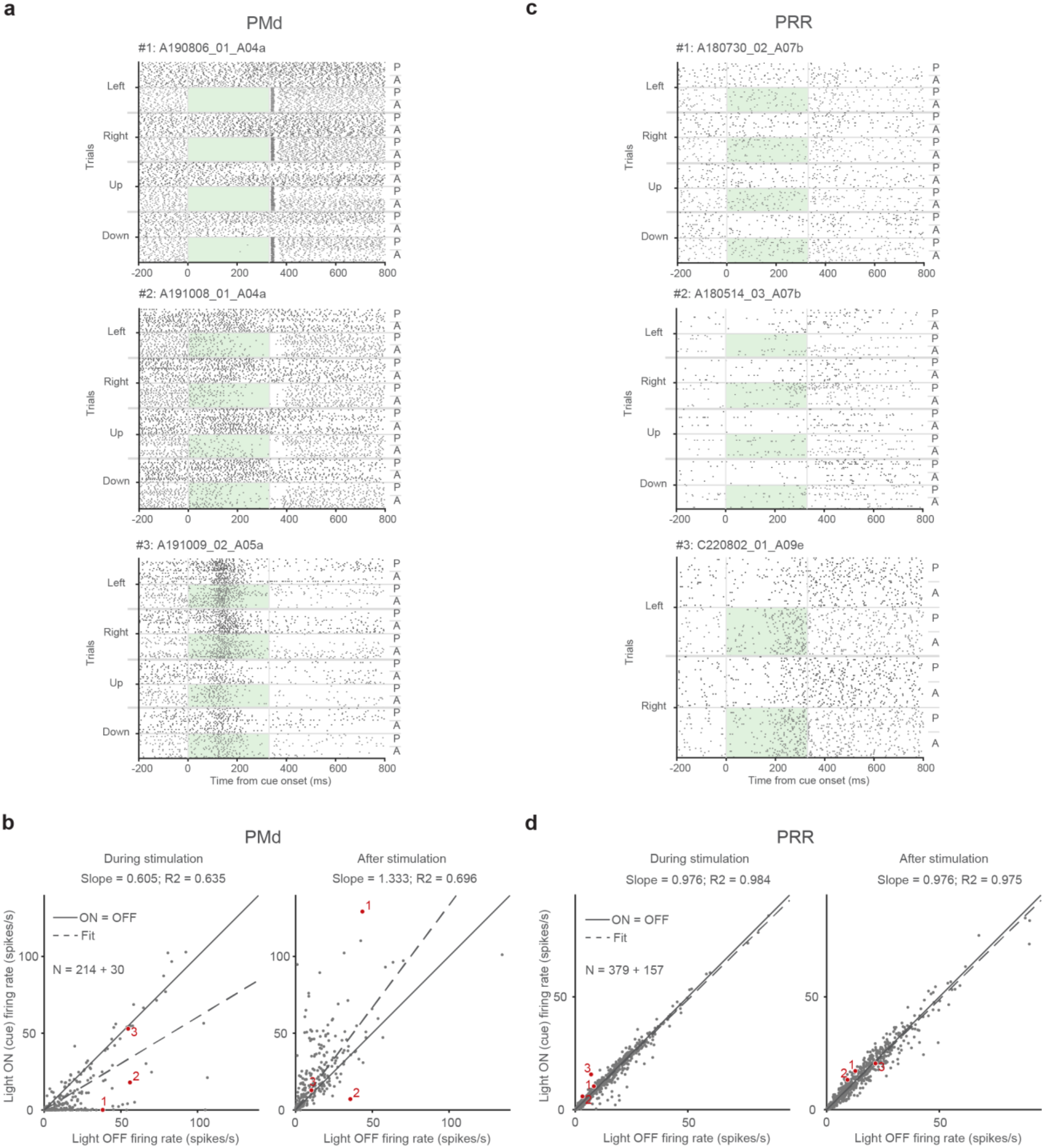
| Single-neuron firing rates in PMd and PRR in OFF and ON-Cue stimulation trials. **a,** Spike rasters of three example PMd units. Rows show individual trials, grouped by cue direction and by light condition, with pro-reach trials (P) and anti-reach trials (A) in each group. Green: light-stimulation interval on ON-Cue trials. **b,** Firing rates on trials in which light was delivered during the visual cue period (ON-Cue; 0-330 ms after cue onset) are compared with rates on trials without light (OFF). Left: during stimulation (90-240 ms after light onset); Right: 0-50 ms after light offset. Each point represents one unit (N = 214 + 30). Red points numbered 1-3 mark the example units in **a**. Solid: unity line; dashed: zero-intercept regression model (slopes, 0.605 and 1.333; R², 0.635 and 0.696; left and right panels, respectively). **c,** As in **a**, for three example PRR units. **d**, As in **b**, for all PRR units (N = 379 + 157), with red points numbered 1-3 marking the example units in **c** (slopes, 0.976 in both windows; R², 0.984 and 0.975; left and right panels, respectively).

**Extended Data Fig. 3.**
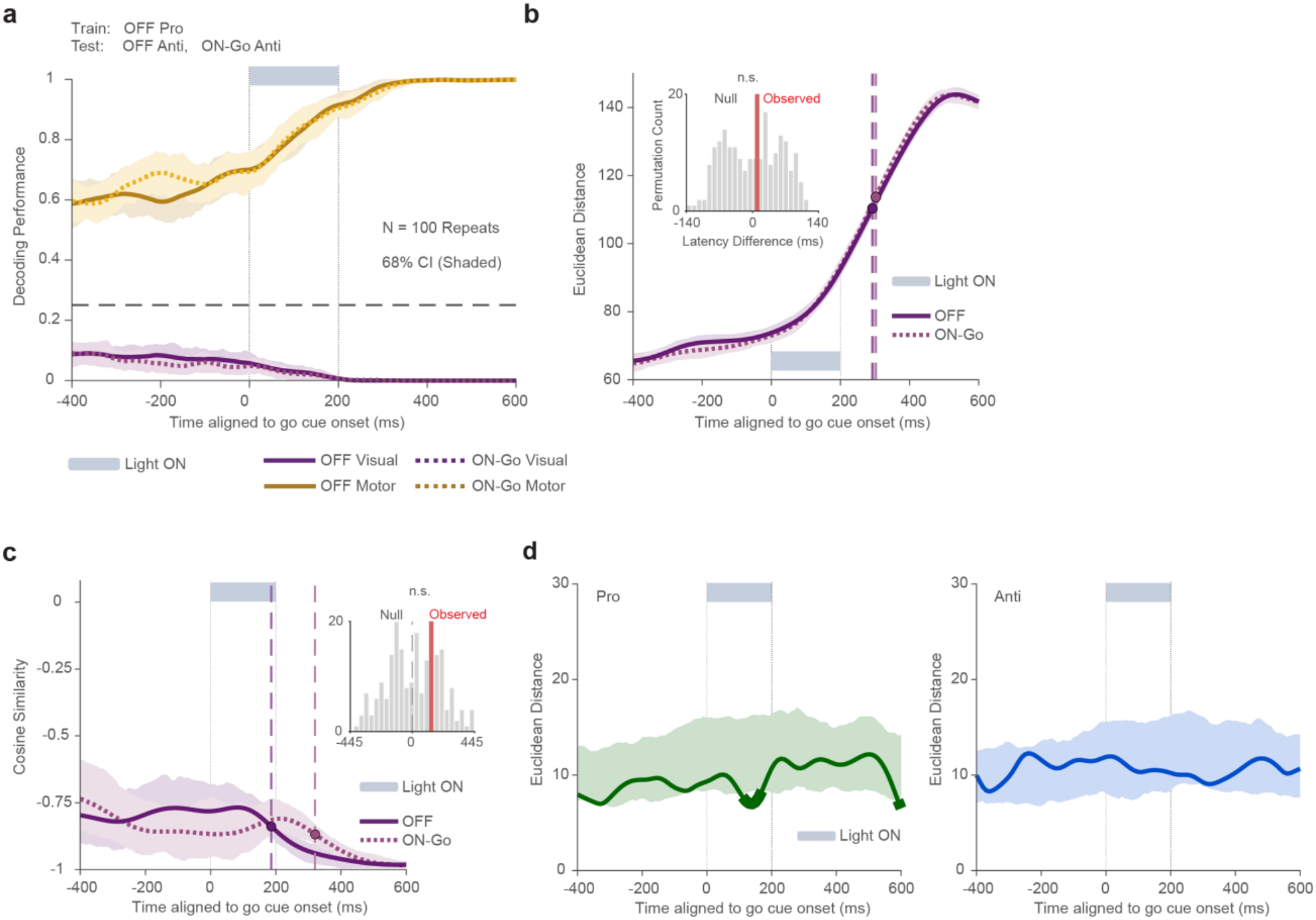
| Effects of cue-period stimulation are not observed during go-period stimulation. All panels show go-cue aligned activity of 123 units, comparing trials without light (OFF) with trials in which light was delivered during the go period (ON-Go). Time zero: go-cue onset; gray background: stimulation period 0-200 ms after go-cue onset. **a**, Visual and motor-goal decoding performance over time for OFF and ON-Go anti-reach trials (equivalent to main Fig. 2a). Transition markers are not shown here because visual-decoding onset and offset, and the cue-to-goal transition do only occur in response to the spatial visual cue, not in response to a go-cue, prior to which PMd and PRR already reflect motor-goal information. **b**, Euclidean distance between neural state-space trajectories for pro and anti trials in OFF and ON-Go conditions, respectively (equivalent to main Fig. 3). The latency of the maximum slope (purple circles) was not significantly delayed in ON-Go trials (two-sided permutation test, p = 0.915). Inset: Observed latency difference compared to null distribution of differences obtained by permuting OFF and ON-Go trial labels (N = 200 permutations). **c**, Cosine similarity between the pro- and anti-reach vector of selectivity (VOSs) in OFF and ON-Go trials; shading shows 16th-84th percentiles (trial-bootstrap, 100 resamples). The minimum-slope latency (purple circles) was not significantly delayed in ON-Go trials (two-sided permutation test, p = 0.517). Inset: Observed latency difference compared to null distribution of differences obtained by permuting OFF and ON-Go trial labels (N = 200 permutations). **d**, Euclidean distance between neural trajectories in the OFF and the ON-Go conditions, separately for pro- and anti-reach trials. Shading shows the 2.5th-97.5th percentiles of the null distribution of distances obtained by permuting OFF and ON-Go trial labels (N = 200 permutations). Thick segments mark significant time bins (two-sided pointwise permutation test, p < 0.05).

## Author Contributions

H.G., M.G.F., and A.G. conceived and designed the study. A.G. supervised the study. H.G. and M.G.F. trained the animals to perform the tasks, and H.G. performed the experiments and collected the data. H.G. developed the analysis software. H.G., J.H., and A.G. analyzed the results. H.G. and J.H. processed and prepared the figures. H.G. and A.G. drafted the manuscript, and A.G. substantively revised the text. All authors reviewed, revised, and approved the final version of the manuscript.

## Acknowledgements

We thank Sina Plümer, Luisa Guo, Leonore Burchardt, Daniela Lazzarini, Ronja Mielsch, Klaus Heisig, and Ralf Brockhausen for help with the animals and technical support.

## Competing Interests

The authors declare no competing financial interests.

## Funding Statement

This study was supported by the Leibniz Association (WGL SAW-2014-DPZ-1) and the German Research Foundation (DFG) Collaborative Research Consortiums CRC-889 “Cellular Mechanisms of Sensory Processing”, CRC-1528 “Cognition of Interaction” and CRC-1690 “Disease Mechanisms and Functional Restoration of Sensory and Motor Systems”, granted to A.G.

## Data Availability

Data for reproducing figures and statistics will be made publicly available through upon publication of the article. Private access to the datasets can be provided to the editors and reviewers upon request during the peer-review process.

## Code Availability

Code for reproducing figures and statistics will be made publicly available through upon publication of the article.

## AI Use Declaration

Generative AI tools (GPT-6 and GPT-6.3, OpenAI) were used solely for (1) post-development code review and bug identification in support of analysis and modeling, and (2) editorial polishing (grammar, spelling, terminology consistency, and figure reference corrections) without altering the academic content. All subsequent code modifications were implemented and executed by the authors themselves. No original text or core algorithms were AI-generated. All edits and outputs were human-verified, and the authors take full accountability for the accuracy, integrity, and reproducibility of the code and the entire manuscript.

## Notes

### Competing Interest Statement

The authors have declared no competing interest.

